# Three DNA conformations from one protein clamp at the ERα–ERE interface

**DOI:** 10.64898/2026.11.30.770333

**Authors:** Zhemin Zhang, Shitao Zhang, William D. Gregor, Edward W. Yu, Sichun Yang

**Affiliations:** Department of Molecular Biology and Microbiology, Case Western Reserve University School of Medicine, Cleveland, OH 44106, USA; Case Comprehensive Cancer Center and Department of Nutrition, Case Western Reserve University School of Medicine, Cleveland, OH 44106, USA

## Abstract

Transcription factor–DNA recognition is understood in atomic detail, yet how a bound protein positions the DNA beyond its site is unknown, because the short oligonucleotides used for crystallography omit the flanks through which local deformation can propagate to neighboring sites. Here we show that sequence-specific recognition and flanking-DNA geometry are mechanically decoupled. Using single-particle cryo-EM, we imaged an estrogen receptor (ER or ERα) DNA-binding-domain dimer bound to a 57-base-pair duplex carrying the consensus estrogen response element (ERE) and its native genomic flanks. Although a duplex this short is expected to behave as a nearly rigid rod, we resolve three DNA conformations (curved, S-shaped and nearly linear) at 3.16–3.20 Å from this 55-kDa complex. The ends of the duplex diverge by up to 38 Å, yet the recognition interface does not change: merging all particles sharpens the protein–DNA contacts to 2.99 Å, and the base readout by Arg211 of the recognition helix is identical in all three. Three-dimensional variability analysis places the three conformations on one continuous bending landscape, not in discrete states. Sequence-dependent calculations and molecular dynamics simulations show that the landscape arises generically: the duplex is intrinsically straight, and its flanks bend thermally from hinges where the protein’s grip ends, with flexibility set by position, not by sequence, and with bend magnitudes by flank length and persistence length alone. Three DNA conformations from one protein clamp at the ERα–ERE interface thus show a transcription factor that fixes only the site it reads and keeps that site insulated from the surrounding DNA, which bends around it as a broad ensemble: the baseline against which the constraints of neighboring proteins can now be measured.

## Introduction

Transcription factor–DNA recognition underlies sequence-specific gene regulation[1, 2], and decades of crystallography have shown how proteins read DNA through base-specific contacts in the major groove[3, 4]. The estrogen receptor (ER or ERα) DNA-binding domain (DBD)–DNA complex was first solved by Schwabe et al.[5] from an 18-base-pair oligonucleotide containing the 15-base-pair vitellogenin A2 consensus estrogen response element (ERE; **Fig. 1A**), a perfect palindrome that ER binds more tightly than other natural EREs[6, 7]. That structure established the paradigm for how nuclear receptors recognize palindromic response elements, but, like the transcription factor–DNA crystal structures that followed, it captured a single conformation and, by using a minimal oligonucleotide, necessarily excluded the flanking DNA. Yet the flanks are where regulatory information may reside: local helix deformation can propagate ∼15 bp to modulate binding at neighboring sites[8], making flanking-DNA geometry a plausible carrier of signal^[9]^. Whether a bound response element fixes its flanking DNA in one conformation or permits a range of them has therefore remained open, and inaccessible to the very method that defined the interface. Using a 57-bp duplex carrying the same consensus ERE extended by its native genomic flanks (**Fig. 1A**), we resolve three ER–DNA conformations, curved, S-shaped and nearly linear, that share an identical DBD–ERE interface yet differ markedly in flanking-DNA trajectory: not discrete states, but representative points on a continuous bending landscape.

**Fig. 1.**
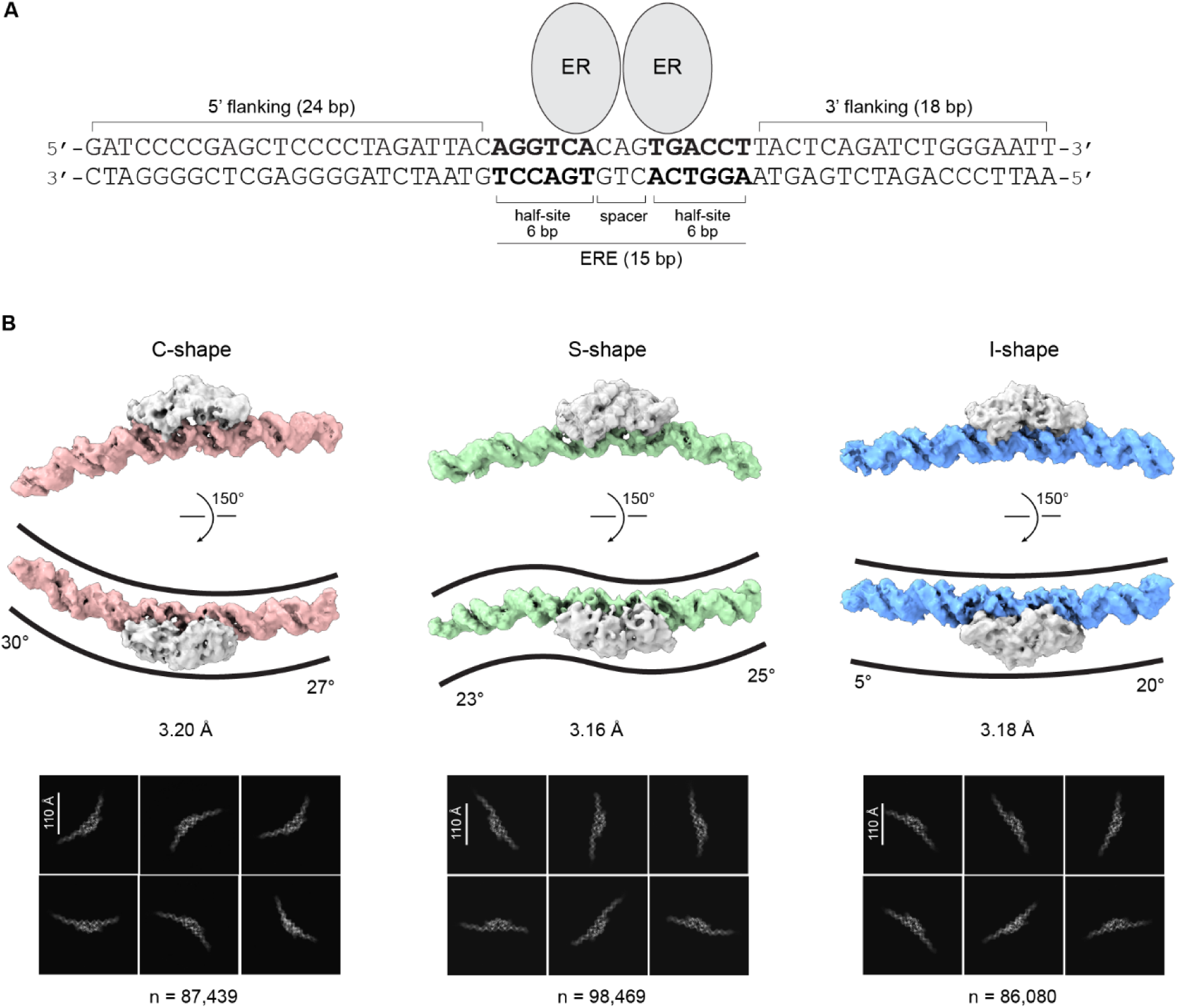
Three DNA conformational states of the ER–DNA complex resolved by single-particle cryo-EM. **(A)** Schematic of the 57-bp DNA duplex encompassing the 15-bp consensus estrogen response element (ERE) from the *Xenopus laevis* vitellogenin A2 promoter, flanked by native genomic sequence (24 bp 5′; 18 bp 3′). Two ER-DBD monomers (gray ovals) bind as a dimer to the palindromic half-sites (AGGTCA and TGACCT), separated by a 3-bp spacer. **(B)** 3D classification reveals three conformational states: C-shape, S-shape, and I-shape, named for the trajectory of the flanking DNA. Each state is shown in two orientations (150° rotation), with protein in white and DNA in state-specific color (red, C; green, S; blue, I). The helical axis trajectory (black curve) is overlaid on the second orientation with center-to-end bend angles for each flank. C bends unidirectionally (30°, 27°); S bends bidirectionally (23°, 25°); I is nearly linear (5°, 20°). All three states refine to 3.16–3.20 Å (FSC = 0.143) with comparable particle populations (7.3–8.4% each of the 1,176,651-particle consensus set; the seven remaining classes were poorly resolved and not analyzed further). Representative 2D class averages are shown below (scale bar, 110 Å).

Whether a duplex this short would bend appreciably at all was not obvious. At 57 bp it lies well within the ∼50-nm persistence length of B-form DNA[10, 11], and the rigid-rod intuition that follows from this — reinforced by single-structure prediction[12], which returns one geometry — suggests a single, near-straight conformation. The one solution measurement available, a gel-based bending assay on ∼127-bp fragments[13, 14], reports a single average bend of 34° and cannot say whether that average reflects one shape or many. Resolving the actual distribution demands atomic detail and an unbiased view of heterogeneity at once, free of crystal packing and ensemble averaging.

Here we resolve that distribution. Single-particle cryo-EM of this ∼55-kDa complex yields three reconstructions at 3.16–3.20 Å in which the duplex is unidirectionally curved (C-shape), bidirectionally curved (S-shape) or nearly linear (I-shape), with termini diverging by up to 38 Å, yet the DBD–ERE interface is preserved in all three. A focused reconstruction merging the particles of all three classes sharpens to 2.99 Å rather than blurring. Had the interface differed between states, merging would have averaged distinct geometries and degraded the map; the sharpening is therefore model-free evidence that the recognition-helix contacts in the major groove, including the Arg211 base readout first identified crystallographically[5], are invariant. Three-dimensional variability analysis of the full particle set shows that the three shapes are not discrete states but representative points on a single continuous bending landscape. Sequence-dependent calculations and molecular dynamics identify that landscape as the thermal flexing of intrinsically straight, unclamped DNA, with the flexibility of each base-pair step set by its position relative to the protein clamp rather than by its sequence. The protein locks the response element; the flanking DNA ranges freely around it. Sequence-specific recognition and flanking-DNA conformation are thus mechanically decoupled, a property that crystallography could not see, that single-structure prediction does not capture, and that should hold wherever a protein grips a short site within longer genomic DNA.

## Results

### Three conformational states of the ER-DNA complex

We reconstituted the ER dimer on a 57-bp duplex carrying the consensus vitellogenin A2 ERE extended by its native genomic flanking sequence (**Fig. 1A**). The construct spanned the DBD (E181–G253), hinge and ligand-binding domain (LBD; L306–P552), with five hinge residues (G262–K266, GRMLK) deleted to improve stability (Methods; **Supplementary Fig. S1A**). Size-exclusion chromatography and SDS-PAGE confirmed complex formation, evident as a binding-induced shift of the elution peak (**Supplementary Fig. S1B**). During grid screening, 2D class averages showed both ER–DNA particles (**Supplementary Fig. S1C**) and free LBD dimers (to be reported separately), and vitrification conditions were optimized to favor the former. From 7,206 micrographs, iterative particle picking and classification yielded 1,176,651 particles suitable for 3D reconstruction (**Supplementary Fig. S2**). The LBD does not appear in the ER–DNA reconstructions: whether tethered through the flexible hinge or dissociated, it occupies no fixed position relative to the DBD–DNA assembly and is averaged out, so every map described below comprises the DBD dimer and the 57-bp duplex, a nucleoprotein complex of ∼55 kDa. The consensus reconstruction of this complex reached 3.2 Å by gold-standard FSC (0.143), demonstrating that single-particle cryo-EM can resolve near-atomic detail at this size.

Heterogeneous 3D classification into ten classes resolved three well-defined conformations: 87,439 (C-shape), 98,469 (S-shape), and 86,080 (I-shape) particles, refining independently to 3.20, 3.16, and 3.18 Å, respectively (**Fig. 1B**). Only these three classes yielded high-resolution reconstructions; the remaining seven showed poorly resolved density and were excluded from detailed conformational analysis. The three states differ in the overall trajectory of the 57-bp duplex: C bends unidirectionally (30° and 27°), S bends bidirectionally (23° and 25°), and I is nearly linear (5° and 20°), as quantified by center-to-end bend angles (Methods).

Representative 2D class averages confirm that the three trajectories are distinguishable in two-dimensional projection (**Fig. 1B**). For a duplex expected to behave as a rigid rod, three distinct shapes were unexpected; as the following sections show, they sample a single broad landscape.

### The conformational heterogeneity resides entirely in the flanking DNA

Superposition of the three maps aligned on the DBD–ERE region reveals that the three states converge at the ERE and diverge progressively in the flanking regions, with separations reaching 38 Å (C–S) and 26 Å (I–C) at the 5’ terminus (**Fig. 2A**). To quantify this divergence, we superposed the three sets of base-pair origins on the ERE region (bp 25–39) using the Kabsch algorithm[15] and computed pairwise inter-state distances along the duplex (Methods). Within the ERE, the three states are indistinguishable: all pairwise RMSDs are ≤0.4 Å, at or below the coordinate precision attainable at 3.16–3.20 Å and therefore set an upper bound on any inter-state difference rather than resolving one. Beyond the ERE boundary, the distances increase monotonically, reaching 38, 26, and 13 Å (C–S, I–C, and I–S, respectively) at the 5’ terminus and 27, 21, and 8 Å at the 3’ terminus (**Fig. 2B**). The 5′ flank diverges more than the 3′ flank, consistent with its greater length (24 versus 18 bp). This divergence is of the magnitude expected for unconstrained DNA, and does not exceed it. Treating each flank as a semiflexible cantilever of its contour length (24 or 18 bp) clamped at the ERE core, the worm-like-chain model (persistence length 50 nm) predicts a root-mean-square tip-tangent deflection of ∼33° (5′) or ∼28° (3′) and a root-mean-square transverse tip displacement of ∼27 or ∼17 Å, so that two independent samples of the distribution are expected to differ at the terminus by ∼38 or ∼25 Å (rms). The observed per-arm bends (5–30°) and pairwise terminal separations (13–38 Å at the 5′ terminus, 8–27 Å at the 3′ terminus) are comparable to these expectations and on average fall below them. The curvature is thus consistent with the thermal flexibility of free DNA of this length and shows no sign of enhancement by the protein. The conformational heterogeneity thus resides entirely outside the protein-binding site: the same dimer makes the same contacts to the same response element in all three states, pointing to a single, shared DBD–ERE interface that anchors all three conformations, a prediction we test directly below.

**Fig. 2.**
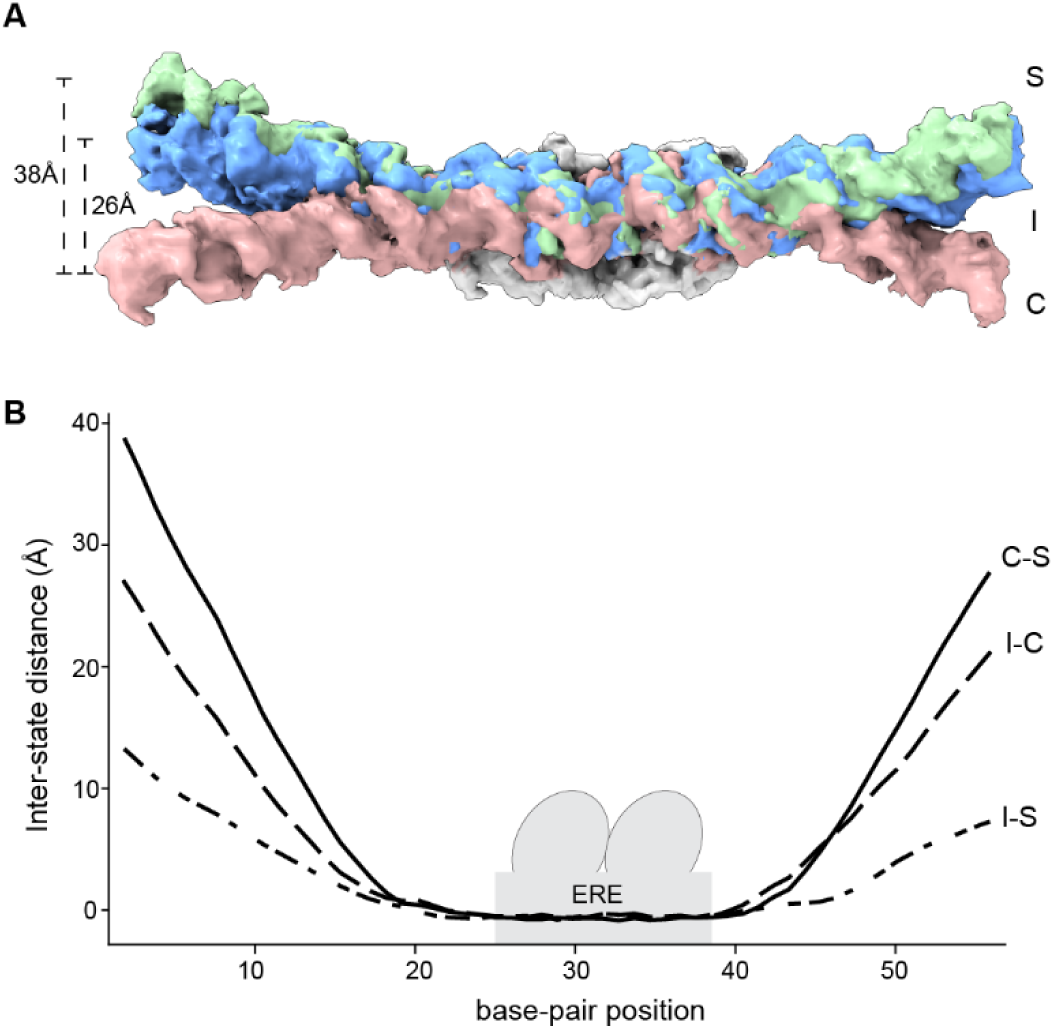
The conformational heterogeneity resides entirely in the flanking DNA. **(A)** Superposition of the three cryo-EM maps aligned on the DBD–ERE region, colored as in Fig. 1, with the protein rotated to the back. The three maps converge at the ERE and diverge progressively in the flanking regions, with separations of up to 38 Å (C–S) and 26 Å (I–C) at the 5’ terminus. **(B)** Pairwise inter-state distance between corresponding base-pair origins along the duplex (C–S, solid; I–C, dashed; I–S, dotted), computed after Kabsch alignment on the ERE (bp 25–39, shaded; ER dimer, inset). Within the ERE, the three states are indistinguishable at the level of the DNA path, base-pair-origin positions agreeing to within 0.4 Å across all pairs, comparable to the coordinate precision at 3.16–3.20 Å, so this value bounds rather than resolves any residual difference, whereas the flanking DNA diverges to up to 38 Å at the 5′ terminus and 27 Å at the 3′ terminus.

### A rigid DBD–ERE interface anchors the conformational diversity

If the three states truly share a single DBD–ERE interface, combining their particles should improve rather than degrade the reconstruction. We tested this by local refinement with a mask encompassing the ERE and the contacting DBD region, merging particles from all three classes (**Supplementary Fig. S2**). Had the interface differed between states, merging their particles would have averaged over multiple geometries and degraded the density; instead, the map sharpens to 2.99 Å, surpassing the resolution of any individual state. Because this test operates on the density itself, independent of any atomic model, it provides direct, model-free evidence that the DBD–ERE interface is invariant across all three conformations (**Fig. 3A**). The local resolution map shows that resolution is highest at the protein–DNA contact region and decreases outward (**Fig. 3B**), consistent with a rigid recognition interface surrounded by increasingly mobile elements.

**Fig. 3.**
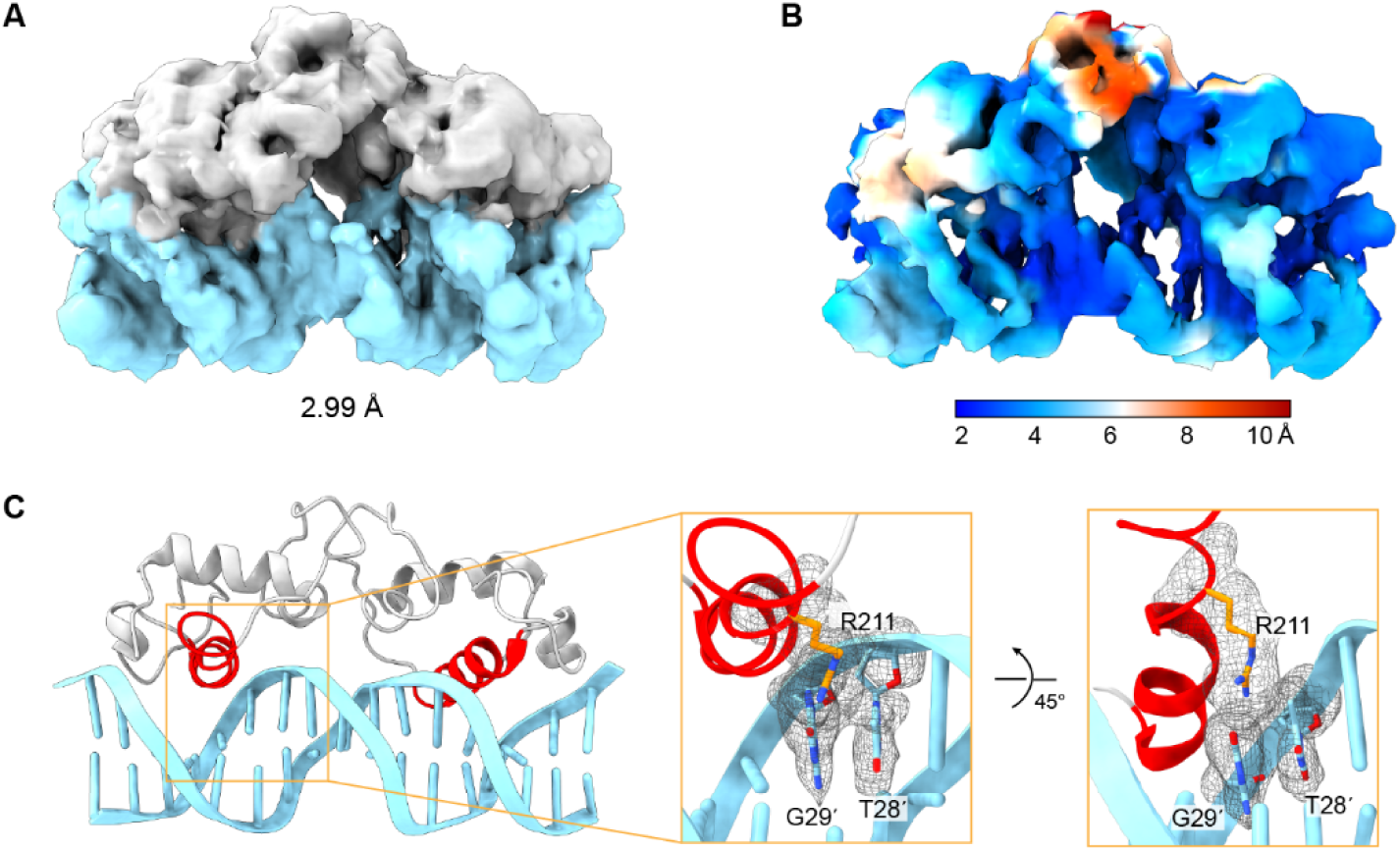
A rigid core DBD–ERE interface anchors the conformational diversity. **(A)** Cryo-EM map of the core DBD–ERE interface at 2.99 Å resolution, obtained by local refinement with a mask encompassing the DBD dimer (gray) and ERE (cyan), combining particles from all three conformational states. **(B)** Local resolution map of the same interface, colored from 2 Å (blue) to 10 Å (red). The highest resolution is achieved at the protein–DNA contact region, confirming a well-ordered interface. **(C)** High-resolution cryo-EM structural model (PDB: 13BY) of the DBD dimer (gray) bound to the ERE (cyan). The recognition helix (red) inserts into the major groove at each half-site, with R211 contacting the complementary-strand bases G29′ and T28′ (orange sticks). Insets show two views of the contact site related by a 45° rotation, with cryo-EM density shown as mesh.

The atomic model built into this map (PDB: 13BY) reveals the structural basis for this invariance (**Fig. 3C**). At each palindromic half-site, the recognition helix inserts into the major groove, where Arg211 makes base-specific contacts to G29′ and T28′ on the complementary strand, the same interactions identified in the 18-bp crystal structure (PDB: 1HCQ)[5].

Superposition confirms the agreement between cryo-EM and crystal structures (RMSD = 0.9 Å over 124 Cα atoms; **Supplementary Fig. S3**). These contacts are preserved across all three conformational states: the recognition helix clamps the ERE through sequence-specific major-groove contacts that are insensitive to the trajectory of the flanking DNA.

### A continuous bending landscape, sampled by three DNA shapes

Are the C-, S- and I-shapes discrete states or samples of a continuum? To distinguish these possibilities, we performed three-dimensional variability analysis (3DVA)[16], which fits a linear subspace of 3D density variation directly to the particle images, on the full consensus set (n = 1,176,651) prior to 3D classification, within a mask enclosing the two flanking arms (Methods). Discrete conformers would segregate into separate modes of the resulting latent distribution. Instead, the distribution is unimodal: particles of the C-, S- and I-shape classes occupy heavily overlapping regions of a single continuous density, their centroids displaced from one another but with no separating boundary (**Fig. 4B**; **Supplementary Fig. S4A**), and the distribution remains a single connected mode across filter resolutions and density thresholds (**Supplementary Fig. S4B,C**). This organization was inaccessible to crystallography, which omits the flanks, and to ensemble-averaged solution measurements, which report only its mean. The protein locks the ERE while the flanking DNA ranges freely around it, radiating from a single rigid DBD–ERE interface along a continuum of trajectories, of which the C-, S- and I-shapes are representative geometries rather than discrete conformers (**Fig. 4A**).

**Fig. 4.**
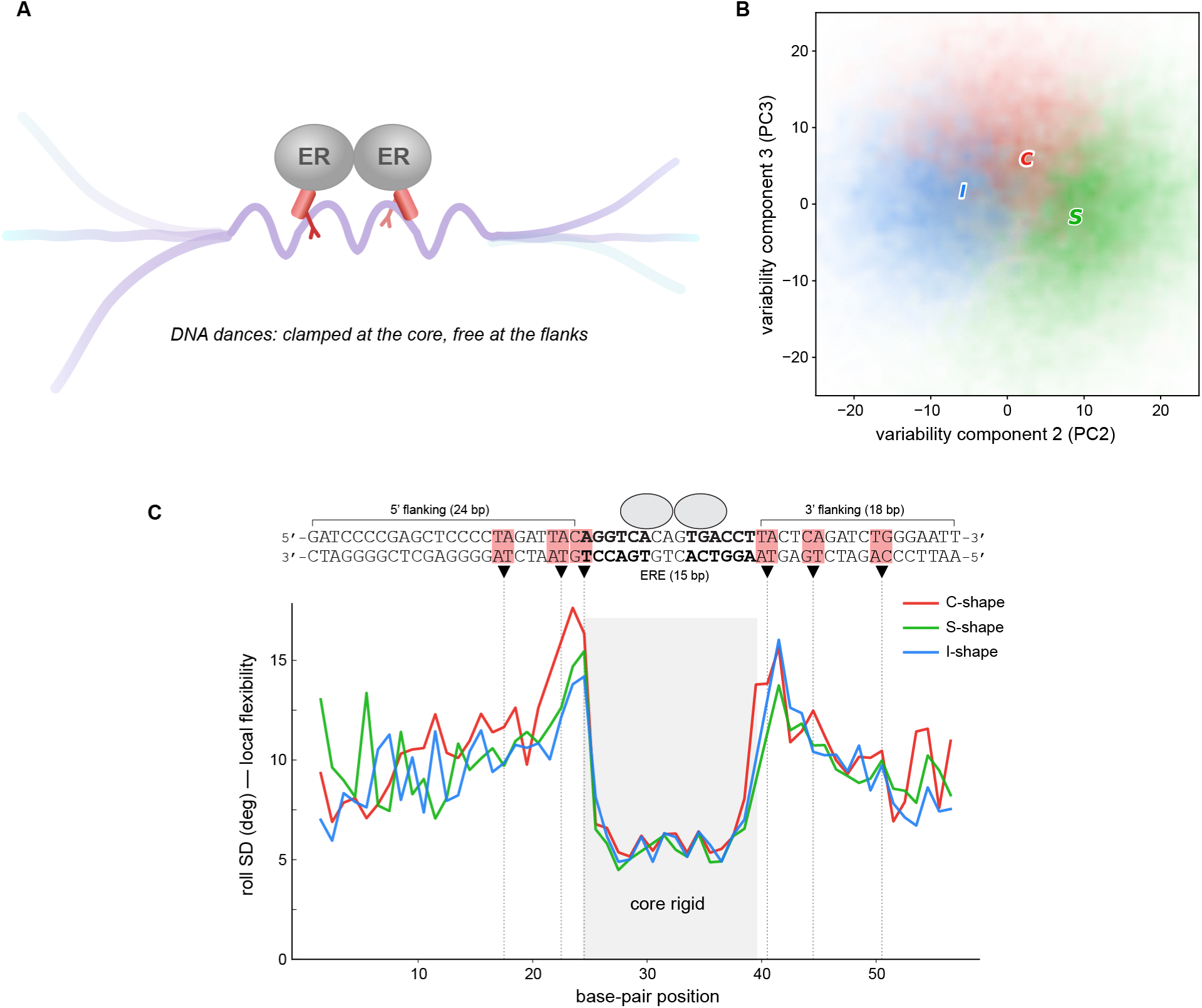
The flanking DNA samples a continuous bending landscape around an invariant protein–DNA interface. **(A)** Schematic: the ER dimer (gray) anchors to the ERE through recognition helices (red) that insert into the major groove and make sequence-specific contacts at each half-site, a common interface across the resolved conformations. The flanking DNA (light purple), unconstrained by protein contacts, samples a range of trajectories rather than a fixed geometry: clamped at the ERE, free at the flanks: one grip, many shapes. **(B)** Conformational landscape from 3D variability analysis of the full consensus particle set (n = 1,176,651; individual particles shown as faint gray dots) in two variability components (PC2 and PC3). Colored density fields show the per-particle distributions of the C-, S-, and I-shape classes (red, green, blue); filled circles mark each class centroid. The three states occupy heavily overlapping regions of a single continuous density with no separating boundaries, representative geometries rather than discrete states. Unimodality and robustness across filter resolutions (6, 8, and 10 Å) are quantified in **Supplementary Fig. S4**. **(C)** Local bending flexibility along the duplex from molecular dynamics of the three states (1 µs explicit-solvent all-atom simulation each; C, red; S, green; I, blue), quantified as the per-step standard deviation of base-pair-step roll. The 57-bp sequence is shown above, with intrinsically soft pyrimidine–purine steps (TpA, CpA/TpG) in the arms marked (shaded red; triangles). The recognition core (bp 25–39, shaded), restrained to its cryo-EM geometry, shows low roll fluctuation, whereas both unrestrained flanks are flexible (∼1.7-fold above the core) in every state. This conserved flank-versus-core flexibility partition provides the physical basis for the continuous landscape in (B): a rigid clamp holds the recognition core invariant while the intrinsically flexible flanks bend freely around it.

What gives rise to this landscape? We asked two questions: whether the flanking sequence is intrinsically curved, and how a duplex clamped only at its center behaves. Sequence-dependent calculation of the free 57-bp duplex shows that it is intrinsically near-straight relative to a phased A-tract control (net bend 13.5° versus 51°; **Supplementary Fig. S5**), so the curvature is not pre-encoded in the sequence. To address the second question, we ran explicit-solvent molecular dynamics simulations from each of the C-, S- and I-shaped models. Because the cryo-EM data establish that the DBD–ERE interface is invariant (**Fig. 3**), we imposed that result as a boundary condition, holding the protein–core assembly to its experimental geometry with an elastic network while leaving the 42 bp of flanking DNA entirely unrestrained (Methods). The simulations therefore do not test core rigidity; they ask what free DNA does when clamped at its center.

The flanks are flexible in a way organized by the clamp, not by sequence. Base-pair-step roll fluctuation, the dominant bending mode, follows a common profile in all three states: lowest inside the clamped core (∼6°), peaking at the two core–flank junctions (∼14°), and settling to an intermediate baseline (∼10°) deeper in the arms (**Supplementary Fig. S6A**). The junctions are thus the softest steps in the duplex — hinges created by the clamp, about which the free arms swing. Intrinsically soft pyrimidine–purine steps[17, 18] do not deviate from this profile: a TpA or CpA step is as rigid as its neighbors in the core, as mobile as its neighbors at the junction, and unremarkable in the arm (**Supplementary Fig. S6B**). A step’s flexibility is set by where it lies relative to the clamp, not by what it is.

Together, these results define the mechanism. The clamp acts on the DNA in two ways: it fixes the fifteen base pairs it contacts, and it makes the two steps at its edges the most deformable in the duplex, so that flank curvature is nucleated at the protein boundary rather than distributed along the arms. The DBD dimer clamps the ERE core through an invariant interface, and the intrinsically straight, unclamped flanks bend thermally around it, with their flexibility organized by the clamp. The observed curvature is DNA flexibility that the protein permits, not sequence-encoded pre-curvature, not protein-imposed deformation, and different extents of this flank flexing generate the C-, S- and I-shapes and the continuum between them.

## Discussion

Recognition and flanking-DNA conformation are decoupled. The same recognition-helix contacts grip the ERE in all three states, a focused reconstruction across the classes sharpens to 2.99 Å rather than blurring, and the flanks trace a continuous range of trajectories. That this range is genuinely continuous, not three discrete shapes or a latent-space artifact, is the central 3DVA result: the distribution is unimodal, remaining a single connected component at every density threshold (30–90%) and across filter resolutions of 6, 8 and 10 Å (**Fig. 4B**; **Supplementary Fig. S4**), where discrete states would split apart. The decoupling places a boundary on DNA-mediated allostery, in which helix deformation at one site propagates ∼15 bp to modulate binding at another[8, 19]. Bending of tens of degrees in the flanks does not propagate inward to the clamped core; the recognition contacts are insensitive to flank trajectory. Whether deformation propagates outward, whether the fixed grip biases how the flanks are presented to neighboring sites, is precisely the possibility the continuum raises, and we return to it below.

The continuum extends rather than overturns the crystallographic picture. Because crystallography necessarily used minimal oligonucleotides that omit the flanks[5], whether a bound element fixes its flanking DNA or permits a range had been inaccessible; restoring the flanks answers this question and places two foundational measurements on common ground. Schwabe’s crystal structure[5] captured a single point in this landscape, the same Arg211 readout we now resolve at 2.99 Å, because its 18-bp construct was too short for heterogeneity to appear. The single 34° bend measured by Nardulli and Shapiro[13, 14] is the ensemble average over the distribution: the end-to-end angles of our three representative states (19°, 53° and 39°) give a population-weighted mean of ∼37°. Because cryo-EM abundances need not match solution equilibrium, we read this as support for the ensemble interpretation rather than a quantitative match. Whether the imperfect EREs governing most estrogen-responsive genes, which ER holds less tightly[6, 7], loosen the clamp and broaden the ensemble further is an open question.

Why does a duplex this short bend at all? At 57 bp it lies well within the ∼50-nm persistence length of B-form DNA[10, 11], yet it is not rigid: each flank is a short worm-like chain, clamped at the ERE and free at its far end — short enough to bend appreciably, long enough to resolve. Such a chain fluctuates within a single shallow basin rather than switching among discrete shapes, unlike topologically closed DNA, in which closure and roll–twist coupling can lock in several configurations[20, 21]. The bends we resolve are comparable in both angle and terminal displacement to those a clamped worm-like chain predicts, and do not exceed them (**Fig. 2B**), so the landscape is generic to protein-clamped DNA rather than peculiar to this complex. Flexibility sets its breadth; what sets each arm’s mean deflection is less clear.

Because the free duplex is intrinsically straight and step flexibility is sequence-independent within the resolution of our simulations, the greater divergence of the 5′ flank is most simply explained by its greater length (24 versus 18 bp), for which the same theory predicts a larger excursion. Whether weak intrinsic curvature or stiffness of the flanking sequence additionally biases the arms is a hypothesis the present simulations cannot resolve. It is, however, directly testable: curved or stiffer flanks should skew the distribution, shorter flanks should narrow it, and longer flanks should admit higher-order modes, each accessible to the same cryo-EM approach on redesigned constructs.

In the cell the flanks are not naked, and the question that follows is what chromatin does to this landscape. Most ERα binding occurs at distal enhancers[22, 23], in nucleosome-depleted regions where a bound receptor is flanked by linker DNA of a few tens of base pairs: the regime studied here, in which each flank is a short cantilever hinged at the clamp. Two properties of the mechanism carry over to that setting. Because tens of degrees of flank bending do not reach the recognition core, a neighboring nucleosome or bound factor that pulls the flanks into a different trajectory would not, by this route, perturb readout of the response element. And because the flanks behave as worm-like chains, chromatin constraints are predictable: a second clamp at a defined distance, a nucleosome edge or a bound cofactor, converts a free cantilever into a doubly clamped segment whose thermal breadth is narrower and whose mean geometry is set by the two clamps, so chromatin context narrows and biases the landscape resolved here rather than adding to it. The naked-DNA ensemble is thus the baseline on which chromatin acts, and it makes a prediction: a nucleosome-flanked or cofactor-bound construct should narrow the distribution by a calculable amount, which the same cryo-EM approach can test. Whether cells exploit this range, by presenting flanking DNA differently to coregulators or to the transcription machinery[8, 19], is a question this structural study raises but does not answer.

The principle is general because the mechanism is. Nothing about it depends on ERα: an intrinsically straight duplex, a protein that grips a short core through invariant sequence-specific contacts, and free flanks long enough to bend thermally but short enough to resolve. Wherever those conditions hold, and they hold for most transcription factors bound within genomic DNA, the same landscape should exist, with a breadth set by flank length and persistence length and a hinge at the clamp edge. Protein binding thus plays the role that topological closure plays in closed DNA[20, 21], the constraint that organizes conformational freedom, but with a continuum rather than a set of locked configurations as its product. The corollary is that single-structure methods, crystallography and prediction alike (**Supplementary Fig. S7**), report one frame of that continuum. Single-particle cryo-EM can now resolve the rest, at a particle size once thought below its reach, and revisiting recognition complexes with their flanks restored may show that decoupled, clamp-organized flexibility is the rule rather than the exception.

## Methods

### DNA duplex preparation

A 57-bp DNA duplex derived from the *Xenopus laevis* vitellogenin A2 (vitA2) promoter was used, comprising the 15-bp palindromic estrogen response element (ERE) together with its contiguous native genomic flanking sequence, 24 bp on the 5′ side and 18 bp on the 3′ side, rather than a synthetic or vector-derived flank[6]. The two complementary oligonucleotides (5′- GATCCCCGAGCTCCCCTAGATTACAGGTCACAGTGACCTTACTCAGATCTGGGAATT-3′; 5′-AATTCCCAGATCTGAGTAAGGTCACTGTGACCTGTAATCTAGGGGAGCTCGGGGATC-3′) were synthesized and annealed in DNA annealing buffer (100 mM potassium acetate, 30 mM HEPES, pH 7.5) by slow cooling.

### ER expression and purification

A construct spanning residues 181–552 of human ER was cloned into the pMCSG7 vector[24], with an N-terminal SNA-Flag tag sequence (SNADYKDDDDK) preceding E181. This region encompasses the DNA-binding domain (DBD; E181–G253) and the ligand-binding domain (LBD; L306–P552); five residues (G262–K266, GRMLK) were deleted from the DBD–LBD linker to improve stability. The construct was transformed into *Escherichia coli* Rosetta 2 (DE3)pLysS cells (Novagen, cat. no. 71401-4), and transformants were selected on ampicillin (100 µg/mL) and chloramphenicol (34 µg/mL).

Cultures were grown at 37 °C with shaking (270 rpm) in TB medium supplemented with 0.2% glycerol, 2 mM MgSO₄, 50 µM zinc acetate, and the appropriate antibiotics. At an OD_600_ of ∼0.6, expression was induced with 0.3 mM IPTG and 20 µM 17β-estradiol, and the cultures were transferred to 16 °C and grown for a further 18 h at 120 rpm. Cells were harvested by centrifugation (5,000 rpm, 15 min, 4 °C) and resuspended in 150 mL IMAC buffer [100 mM HEPES (pH 7.4), 500 mM NaCl, 50 mM L-arginine, 50 mM L-glutamate, 10% glycerol, 20 µM 17β-estradiol, 50 µM zinc acetate, 1 mM PMSF, 10 mM β-mercaptoethanol, 20 mM imidazole, and EDTA-free protease inhibitor cocktail (Roche, cat. no. 5056489001)]. Cells were lysed using an Avestin EmulsiFlex-C3 high-pressure homogenizer, the lysate was clarified by centrifugation, and the supernatant was applied to HisPur cobalt resin (Thermo Scientific, cat. no. 89965). The eluate was buffer-exchanged on a Sephadex G-25 desalting column (Cytiva, cat. no. 17140801) into storage buffer [10 mM CHES (pH 9.5), 500 mM NaCl, 50 mM L-arginine, 50 mM L-glutamate, 5 mM DTT, 50 µM zinc acetate, 20 µM 17β-estradiol, and 5% glycerol], and the His-tag was removed by overnight cleavage with TEV protease (expressed and purified in house).

The sample was concentrated in a 30 kDa MWCO centrifugal concentrator (pre-treated with 1% PVP to reduce protein adsorption), filtered, and resolved on a HiLoad 16/600 Superdex 200 pg column (Cytiva, cat. no. 28989335) equilibrated in the same buffer at 4 °C. Peak fractions from size-exclusion chromatography (SEC) were assessed by SDS-PAGE, alongside samples taken at key purification steps (pre-TEV, post-TEV, and post-SEC) for quality control.

### Assembly of ER–DNA complex

Purified protein was diluted to <0.3 mg/mL, combined with the annealed double-stranded DNA (dsDNA) at a protein dimer:dsDNA molar ratio of 1:1.2 to 1:1.5, and dialyzed overnight at 4 °C against DNA-binding buffer [50 mM Tris (pH 9.0), 150 mM NaCl, 5 mM DTT, 50 µM zinc acetate, and 20 µM 17β-estradiol (Sigma, E8875)]. The assembled complexes were purified by size-exclusion chromatography on a Superdex 200 Increase 10/300 GL column (Cytiva, cat. no. 28990944) equilibrated in the same buffer, and peak fractions were analyzed by electrophoretic mobility shift assay on 1.5% agarose gels in TAE buffer, stained with GelCode Blue Safe protein stain (Thermo Scientific, cat. no. 24596) and destained overnight in distilled water.

### Electron microscopy sample preparation

Fresh peak fractions containing the ER–DNA complex were collected from SEC and concentrated to 2.5 mg/mL (protein concentration) using a 3.5 kDa MWCO centrifugal concentrator. A 3 µl sample was applied to glow-discharged holey grids (UltrAuFoil Au R1.2/1.3, 300 mesh), blotted for 3.5 s, and plunge-frozen in liquid ethane using a Vitrobot Mark IV (Thermo Fisher). The grids were loaded into a Titan Krios cryo-electron microscope operated at 300 kV, equipped with a Gatan BioQuantum imaging filter (GIF) and a K3 Summit direct electron detector (Gatan). Micrographs were recorded using SerialEM[25] in correlated double sampling (CDS) mode at a nominal magnification of 81,000×, corresponding to a calibrated pixel size of 1.07 Å (super-resolution, 0.535 Å/pixel), with a defocus range of −0.8 to −1.5 µm. The slit width was set to 20 eV to remove inelastically scattered electrons. Each micrograph received a total specimen dose of 40.5 e⁻/Å² over 50 frames.

### Cryo*-*EM data processing

Micrographs of the ER–DNA complex were motion-corrected using patch-based alignment in cryoSPARC (v4.7.1)[26], and contrast transfer function (CTF) parameters were estimated using Patch CTF[27]. After manual inspection to discard poor images, 7,206 micrographs were retained. Autopicking in cryoSPARC yielded an initial set of 8,693,406 particles, which was cleaned through several iterative rounds of 2D classification to remove false picks, poorly defined classes, and ice contamination. A subset of these refined particles was then used to train a Topaz model (v0.2.5a)[28] for a second round of automated picking, ultimately yielding 1,176,651 particles. These particles were subjected to 2D classification, ab-initio reconstruction, and homogeneous refinement, followed by heterogeneous 3D classification into 10 classes, which resolved three conformations. After additional 2D classification, non-uniform refinement of the three productive classes produced cryo-EM maps at 3.20 Å, 3.16 Å, and 3.18 Å resolution for the C-, S-, and I-shaped DNAs, respectively, based on the gold-standard Fourier shell correlation (FSC = 0.143). To resolve the common core ER–ERE interface, the three classes were combined and subjected to 2D classification, non-uniform refinement, and local refinement, reaching 2.99 Å (**Supplementary Figure S2**).

### Model building and refinement

Model building of the core ER–ERE interface was based on the 2.99 Å cryo-EM map. The existing crystallographic structure (2.40 Å; PDB 1HCQ)[5] was fitted into the map using ChimeraX (v1.11.1)[29], rebuilt in WinCoot (v0.9.8.95 EL)[30, 31], and refined in PHENIX (v2.0.5936)[32]. The final atomic model was evaluated using MolProbity[33]. Statistics for data collection, reconstruction, and refinement are provided in Supplementary Table S1.

### DNA trajectory analysis

An initial AlphaFold model of the DBD–DNA complex was morphed into each EM map using ISOLDE (v1.7)[34] within ChimeraX (v1.11.1)[29], with base-pairing restraints applied to preserve duplex geometry. This yielded three structural models corresponding to the C-, S-, and I-shaped maps, each of which was analyzed with DSSR (v2.8.1)[35]. Center-to-end and end-to-end bend angles were computed from the base-pair reference-frame origins obtained by DSSR. For each state, a reference axis was defined by fitting a line through the 15 ERE-region base-pair origins (bp 25–39) by singular value decomposition (SVD), yielding the principal direction of the protein-bound DNA segment. Terminal tangent vectors were defined as the direction from base pair 1 to base pair 5 (5’ flank) and from base pair 53 to base pair 57 (3’ flank). The center-to-end bend angle for each flank is the angle between the ERE reference axis and the corresponding terminal tangent: θ = arccos(*v*_ERE_ ꞏ *v*_terminal_), where *v*_ERE_ and *v*_terminal_ are the unit vectors of the SVD-fitted ERE axis and the terminal tangent, respectively. This yields two angles per state, one per flank, that independently quantify the deflection of each flanking arm from the ERE axis. The end-to-end bend angle is the angle between the 5’ and 3’ terminal tangent vectors, yielding values of 53° (C), 39° (S), and 19° (I).

The population-weighted average end-to-end bend angle (37°) was computed using the particle fractions from 3D classification. To quantify pairwise divergence along the duplex, the three sets of base-pair origins were first superposed on the ERE region (base pairs 25–39) using the Kabsch algorithm[15]. The three-dimensional distance between corresponding origins was then computed for each state pair (I–C, I–S, C–S) at all 57 positions. Within the ERE region, mean pairwise distances were 0.19–0.40 Å across all pairs, increasing progressively through the flanks up to 38 Å at the terminal base pairs. These three full-duplex models are DNA-path models, an AlphaFold starting model morphed into each map with base-pairing restraints, intended to define the helical-axis trajectory and bend angles, not refined atomic models; the atomic model of the protein–DNA interface is the 2.99 Å core structure (PDB 13BY).

### 3D variability analysis

To test whether the C-, S-, and I-shapes are discrete conformers or samples of a continuum, we performed 3D variability analysis (3DVA)[16] in cryoSPARC (v4.7.1)[26] on the full consensus particle set (n = 1,176,651), using the consensus alignments prior to heterogeneous classification so that the input was unbiased toward any conformation. Particles were first aligned by homogeneous refinement and then locally refined against a mask covering the invariant DBD–ERE core, registering every particle on the rigid interface so that variability in the flanking arms would reflect genuine conformational signal rather than alignment error. 3DVA was then run with three variability components and C1 symmetry, within a soft mask enclosing the two flanking-DNA arms, so that it reported the conformation of the flanking DNA rather than rigid-body or alignment differences elsewhere in the complex. Filter resolutions of 6, 8, and 10 Å gave consistent results; the 8 Å result is reported as primary. Per-particle latent coordinates were assessed for modality by one-dimensional histograms, two-dimensional kernel-density estimates, and three-dimensional density isosurfaces, and by connected-component labeling of the binned three-component latent volume across density thresholds of 30–90% of maximum, for which a continuum yields a single connected component and discrete states two or more (**Supplementary Fig. S4**). The C-, S-, and I-shape classes were located within this latent space by matching particle UIDs between the classification and 3DVA outputs.

### Conformational simulations and analyses

Explicit-solvent all-atom models of the DBD dimer bound to a 57-bp ERE-containing duplex were built for each of the three DNA conformations (C-, S- and I-shape) with CHARMM-GUI v3.7[36], using the Amber ff19SB[37] (protein) and OL15[38] (DNA) force fields with OPC water. Each model was placed in a 250 × 120 × 120 Å box and neutralized to 150 mM NaCl. The long (250 Å) box axis was aligned with the DNA to accommodate flanking arms, keeping the DNA termini >20 Å from the nearest periodic image throughout.

Because the biological question concerns bending of the flexible flanking DNA around a conformationally invariant, protein-clamped core, restraints were designed to preserve the protein–core clamp and the Watson–Crick duplex while leaving the flanking arms free to bend. *(i) Elastic network.* The DBD dimer and ERE core were held by distance restraints, derived from each state’s equilibrated reference, between protein Cα (residues 184–252 of each DBD monomer; 138 in total, matching the modeled residues in Table S1) and core DNA backbone atoms (central 15 bp, both strands): node pairs within 10 Å and >2 residues apart were restrained to their reference separation (half-width 0.5 Å; 2 kcal mol⁻¹ Å⁻²), with protein–DNA interface pairs held more tightly (12 Å radius, denser DNA nodes, 5 kcal mol⁻¹ Å⁻²) and core-edge pairs tapered. This preserves the clamp’s shape while letting it translate, rotate and breathe as a unit, avoiding the boundary strain of positional pinning; the flanking arms carried no such restraints and were free to bend. *(ii) Duplex integrity.* All 57 base pairs were maintained by restraints on Watson–Crick hydrogen-bond partners (AꞏT: N1–N3, N6–O4; GꞏC: N1–N3, N2–O2, O6–N4; interior 15, terminal 8 kcal mol⁻¹ Å⁻²) and on the C1′–C1′ pair width (∼10.5 Å, 8 kcal mol⁻¹ Å⁻²). To prevent slow axial elongation and unwinding of the unclamped arms, two-sided restraints held consecutive same-strand backbone distances (P–P ∼7 Å, 12 kcal mol⁻¹ Å⁻²; C1′–C1′ ∼5.9 Å, 8 kcal mol⁻¹ Å⁻²) within a ±0.8 Å flat bottom. As a nearest-neighbor backbone distance is nearly insensitive to inter-base-pair roll (<0.6 Å for a 30° roll) but grows under elongation, these suppress stretching without resisting bending, confirmed by the arms’ per-step roll fluctuation being unchanged relative to runs without them.

Simulations used pmemd.CUDA (Amber22)[39]. After energy minimization and equilibration, production was run in the NVT ensemble at 300 K (Langevin thermostat, 1.0 ps⁻¹). Hydrogen mass repartitioning[40] enabled a 4-fs time step, with bonds to hydrogen constrained by SHAKE; long-range electrostatics used particle-mesh Ewald (8 Å cutoff), and coordinates were saved every 100 ps. For each state a single 1.2-µs trajectory was generated, of which the first 200 ns were discarded and the remaining 1 µs analyzed. Local observables (base-pair-step flexibility, core geometry, interface contacts) converged within the first 200 ns and are reported quantitatively; large-amplitude arm swinging is a slower collective motion not converged in a single trajectory and was not used for any quantitative comparison.

Conformational analyses were conducted as follows. *(1) Base-pair-step flexibility.* Base-pair and base-pair-step parameters were computed over the full duplex with AmberTools[41]. Local flexibility was quantified from base-pair-step roll, the dominant DNA bending mode, as its per-step standard deviation across the trajectory, from which a quasi-harmonic bending entropy (TꞏΔS at 300 K, referenced to the clamped core) was derived. Frames in which the base-pair reference frame became ill-defined at sharply bent steps (|roll| > 40°) were excluded; Watson–Crick hydrogen-bond distances confirmed these pairs remained intact (N–N <5 Å in all frames), identifying them as reference-frame artifacts rather than base-pair opening, so the reported flexibility is a conservative lower bound. *(2) Step classification.* Steps were grouped as clamped core (the ERE recognition core), free flank (flanking-arm steps), and flexible steps (intrinsically soft pyrimidine–purine steps: TpA, CpA/TpG), following established deformability categories[17, 18].

### Ground-state DNA shape

To assess whether the flanking-DNA sequence is intrinsically curved independent of protein binding, the sequence-dependent ground-state helical shape of the free 57-bp duplex was computed with cgNA+[42] and compared, at identical length, to a control sequence containing phased A-tracts (a canonical intrinsically curved motif). The two ground states were compared by net end-to-end bend angle, end-to-end distance relative to contour length, and maximum deviation of the helical axis from a straight rod. Because both duplexes are computed with the same model at identical length, systematic biases of cgNA+ may affect both and largely cancel in the comparison; the conclusion rests on the native duplex being several-fold straighter than a canonical curved control, not on the absolute value of its predicted bend.

### Worm-like-chain estimate

The magnitude of flank bending was compared with the expectation for a semiflexible cantilever. Each flanking arm was treated as a worm-like chain of contour length *L* (24 bp ≈ 8.2 nm for the 5′ arm, 18 bp ≈ 6.1 nm for the 3′ arm; 0.34 nm bp⁻¹), clamped at the ERE core and free at its far end, with persistence length *l*p = 50 nm[10, 11]. For such a chain the tangent angle undergoes a random walk along the contour, so each of the two transverse tangent components at the free end has variance *L*/*l*p and the root-mean-square deflection of the tip tangent from the clamp axis is θ_rms_ = sqrt(2*L*/*l*p), giving ∼33° (5′) and ∼28° (3′). Integrating the tangent along the contour, the transverse tip displacement has variance 2*L*³/(3*l*p), giving root-mean-square excursions of ∼27 Å (5′) and ∼17 Å (3′). Because the three cryo-EM states are independent samples of this distribution, the expected separation between the tips of any two states is sqrt(2) times the rms excursion, ∼38 Å (5′) and ∼25 Å (3′), the quantity compared with the pairwise inter-state distances in the Results. The tip-tangent deflection is compared directly with the center-to-end bend angles (**Fig. 1B**), which measure the same angle. Both estimates treat the full arm as the cantilever; defining the arm up to the bp 1–5 tangent window used for the bend-angle calculation shortens *L* by ∼4 bp and lowers the 5′ estimates by ∼2–3°, within the precision of the comparison.

## Acknowledgments

We thank Drs. Xinghong Dai and Zhongjun Mou for their generous help and advice in the early stages of the project. Cryo-EM data were acquired and assessed at the Cleveland Center for Membrane and Structural Biology.

## Author contributions

S.Y. and E.W.Y. conceived the study. S.Z. purified the protein and reconstituted the protein–DNA complex. Z.Z. and S.Z. screened cryo-EM grid conditions. Z.Z. designed the data acquisition strategy and collected cryo-EM data. S.Y. and S.Z. performed single-particle reconstruction and model building and refinement with assistance from W.D.G. S.Y. performed sequence-dependent calculations, molecular dynamics simulations and 3D variability analysis. S.Y., Z.Z., and S.Z. wrote the manuscript. All authors reviewed and edited the manuscript.

## Data, code, and materials availability

Cryo-EM maps have been deposited in the Electron Microscopy Data Bank under accession codes EMD-77362 (C-shape), EMD-77363 (S-shape), and EMD-77361 (I-shape); the focused core DBD–ERE interface map and its atomic model are deposited as EMD-76951 and Protein Data Bank entry 13BY, respectively. Per-particle 3DVA latent coordinates and C/S/I class assignments for the consensus particle set (n = 1,176,651), together with the Python scripts used for the modality analysis and figure generation, are available at https://github.com/sichyang/ER-57bpDNA-cryoEM-3DVA and archived at Zenodo (DOI: 10.5281/zenodo.20649656). Expression plasmids are available from S.Y. under a material transfer agreement with Case Western Reserve University. All other data needed to evaluate the conclusions are present in the paper or the supplementary materials.

---

**Supplementary Figure S1.**
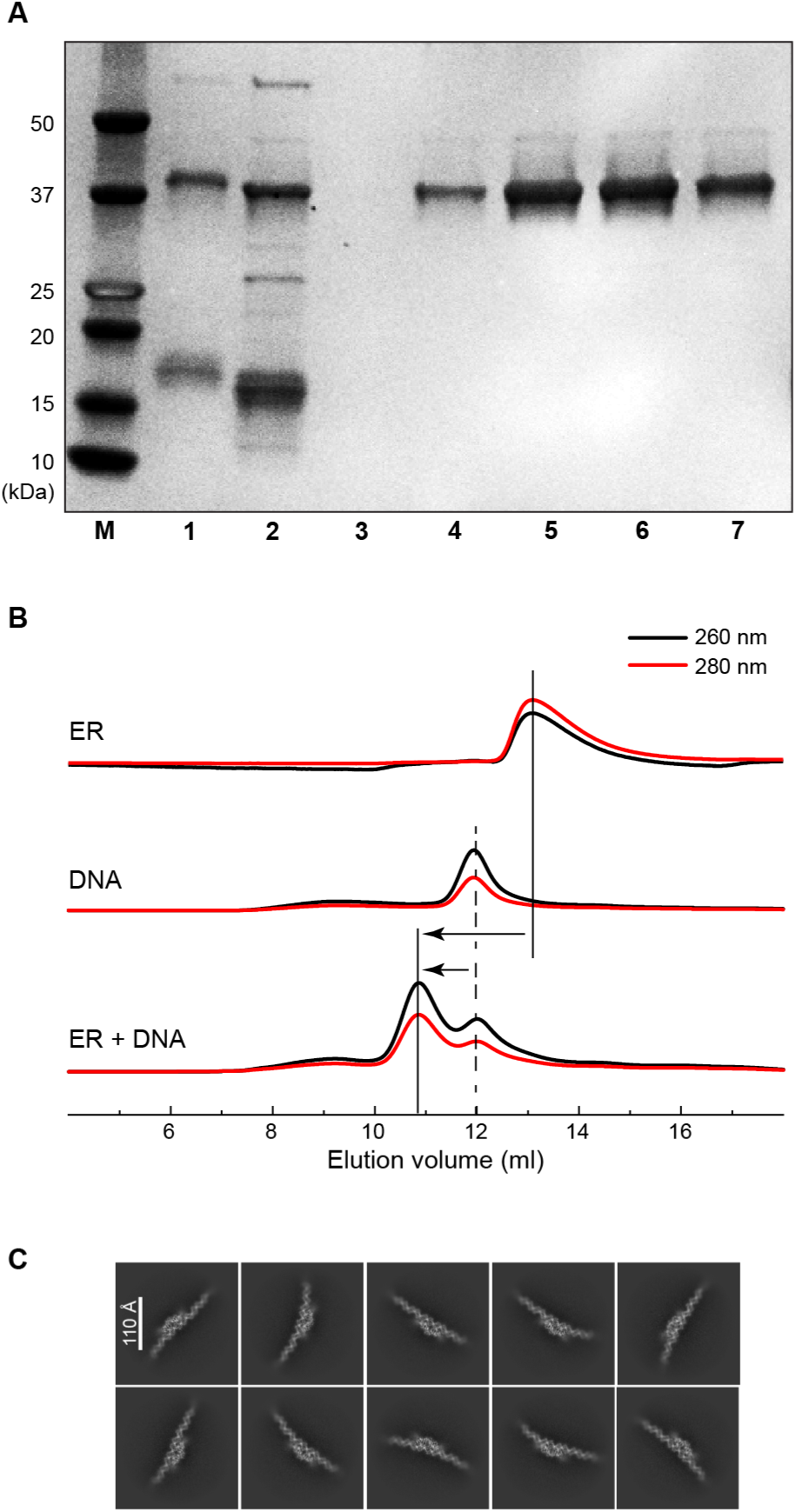
Sample preparation and cryo-EM grid screening. (**A**) SDS-PAGE of purification fractions. Lane M, molecular-weight marker; lanes 1 and 2, cobalt-affinity eluate before and after His-tag cleavage by TEV protease; lane 3, control SEC fraction with little or no protein; lanes 4–7, SEC fractions containing the cleaved protein. (**B**) Size-exclusion (FPLC) elution profiles of ER alone, 57-bp DNA alone, and the ER–DNA mixture, monitored at 260 nm (DNA, black) and 280 nm (protein, red). Complex assembly shifts both the ER and DNA peaks to a larger apparent size (arrows), with excess free DNA remaining as a later minor peak (dashed line). (**C**) Representative 2D class averages of the elongated ER–DNA complex (110 Å scale bar). Free LBD dimers were also observed, and vitrification conditions were screened to favor the ER–DNA complex.

**Supplementary Figure S2.**
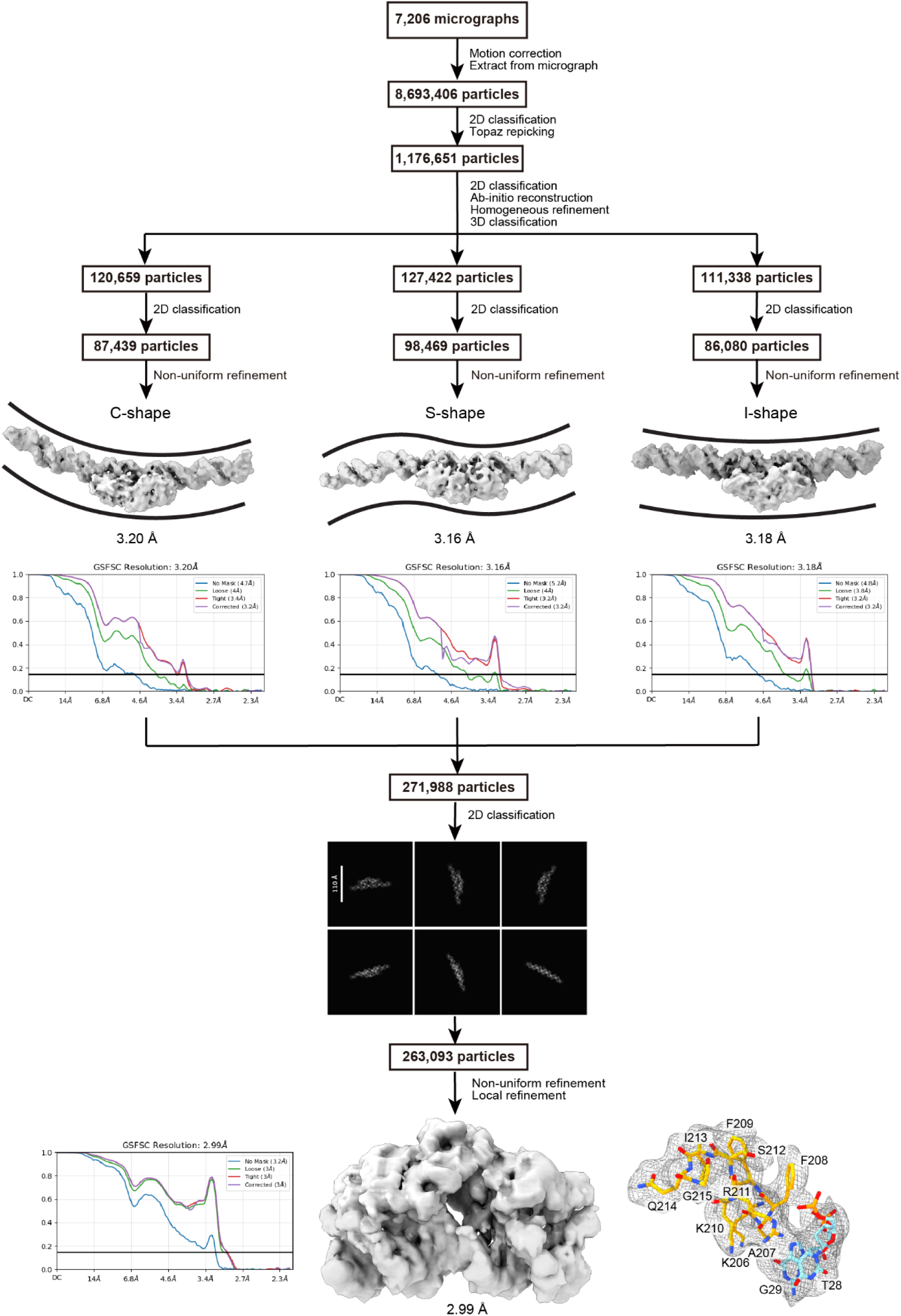
Data processing workflow for the ER in complex with a 57-bp DNA duplex. (**Top**) The full set of particle images was classified into **(middle)** three shapes, each shown with its gold-standard Fourier shell correlation (GS-FSC) curve. **(Bottom)** Combining the three classes enabled local refinement of the common core DBD-ERE interface, shown with representative 2D classes, its GS-FSC curve, the EM map of the full interface, and a representative close-up of the local density.

**Supplementary Figure S3.**
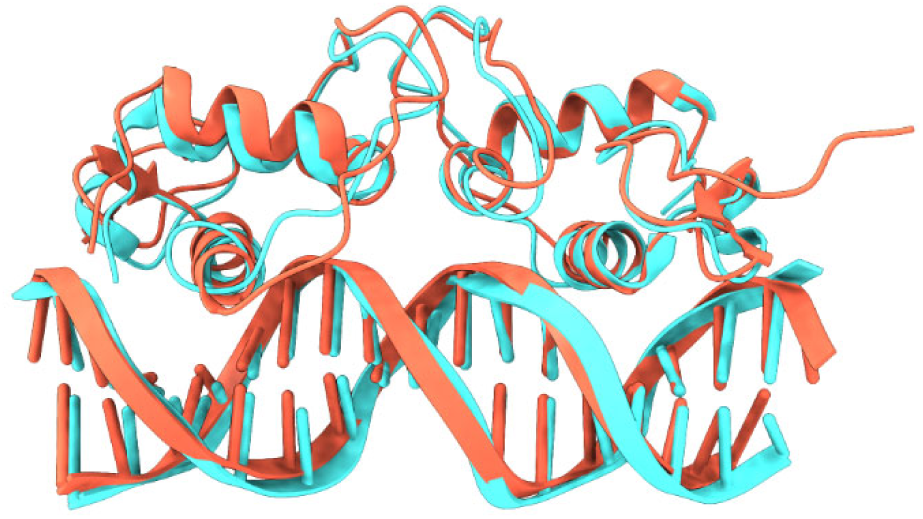
Superposition of the cryo-EM structure (13BY.pdb, cyan) and X-ray structure (1HCQ.pdb, tomato red) of the core ER–ERE interface. The two models align with an RMSD of 0.9 Å across 124 Cα atoms.

**Supplementary Figure S4.**
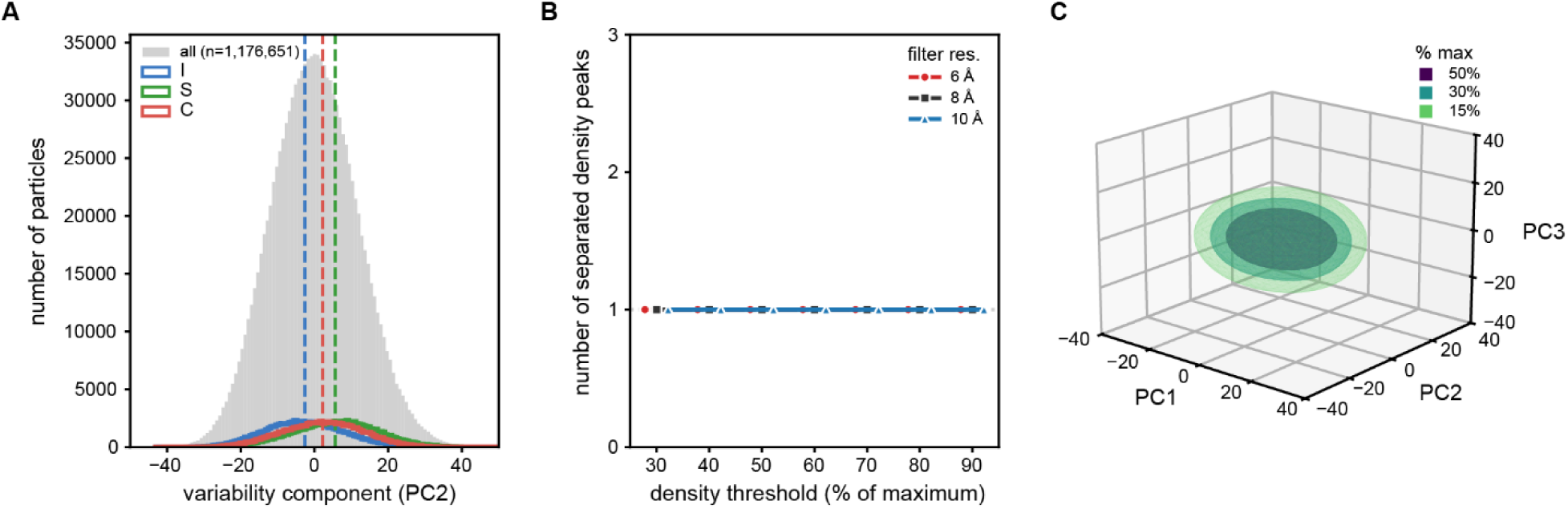
The flanking-DNA latent distribution is a single, robust unimodal mode. 3D variability analysis of the full consensus particle set (n = 1,176,651), using a soft mask over the two flanking-DNA arms. (**A**) Distribution of particles along a variability component (PC2); the C-, S-, and I-shape classes (colored outlines, dashed lines at class means) overlap within a single unimodal distribution (gray, all particles). (**B**) Number of separated density peaks in the full three-component latent volume as a function of density threshold, for three independent 3DVA runs at 6, 8, and 10 Å filter resolution. The distribution remains a single connected mode at every threshold across all three runs (**C**) 3D density isosurfaces of the same landscape (50%, 30%, and 15% of maximum) form a single nested-shell mode. Together these analyses establish that the C-, S-, and I-shapes are representative geometries sampled from a continuous bending landscape rather than discrete conformational states.

**Supplementary Figure S5.**
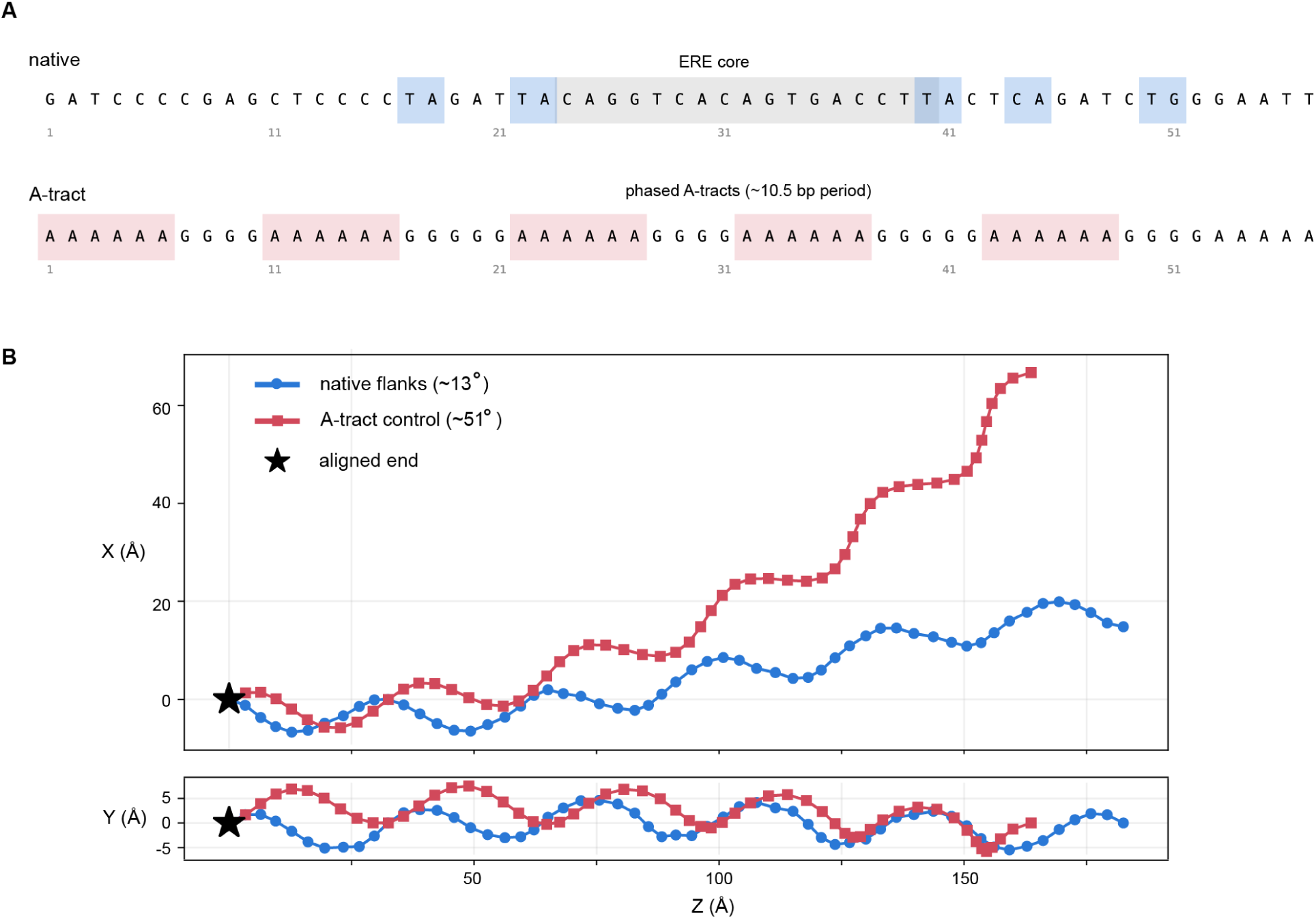
The free ERE-containing duplex is intrinsically straight. Sequence-dependent ground-state shape of the free 57-bp duplex, computed with the cgNA+ model, compared at identical length to a control sequence containing phased A-tracts (a canonical intrinsically curved motif). **(A)** Sequences of the two duplexes. In the native duplex the 15-bp ERE core is shaded gray, and pyrimidine–purine (TA, CA, TG) steps in the flanks and core are highlighted in blue. In the A-tract control, A₆ tracts (red) are phased with a ∼10.5-bp period, placing successive tracts on the same face of the helix. **(B)** Predicted helical-axis trajectories of the native ERE duplex (blue circles) and the A-tract control (red squares), shown as X (upper) and Y (lower) displacement versus position along the axis (Z); trajectories are superimposed at one end (star). The ERE axis remains close to straight over its full length, whereas the A-tract axis is strongly and progressively curved, giving net end-to-end bend angles of ∼13° for the native duplex and ∼51° for the A-tract control. The intrinsic straightness of the free ERE duplex indicates that the curvature observed in the bound complexes is not encoded in the DNA sequence.

**Supplementary Fig. S6.**
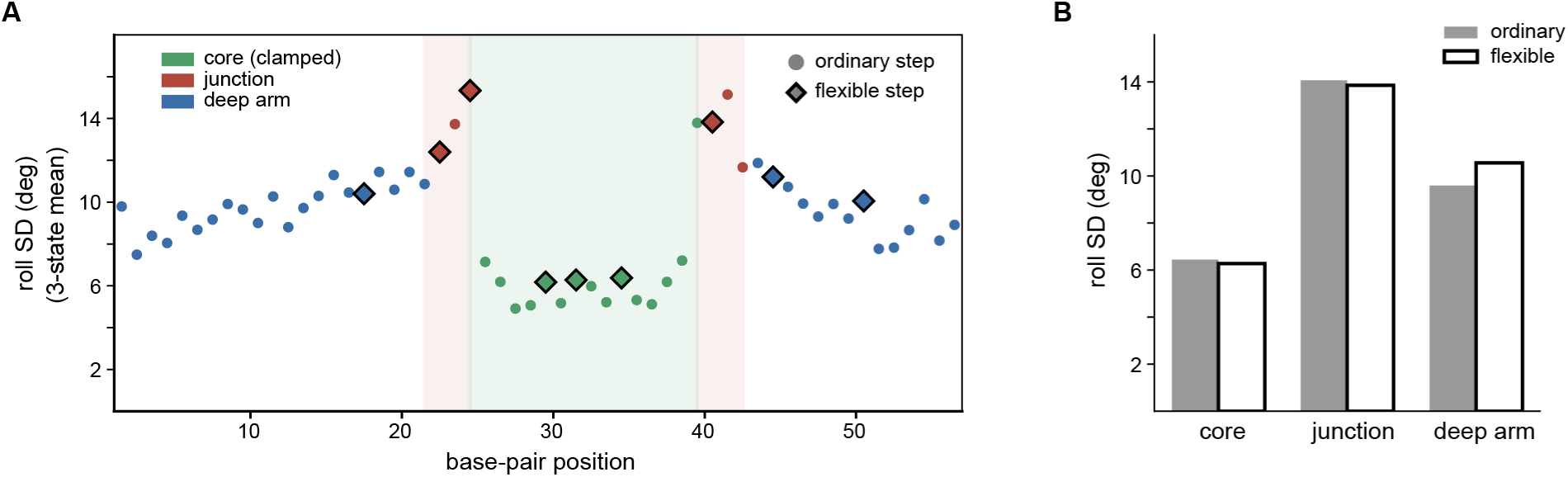
DNA flexibility is organized by position relative to the protein clamp, not by sequence. **(A)** Per-step roll standard deviation (mean over the three states) versus position, colored by region: clamped core (green), core–flank junction (red), and deeper flank (blue). Intrinsically soft pyrimidine–purine steps (TpA, CpA/TpG; diamonds) are shown against ordinary steps (circles). Roll fluctuation is lowest in the clamped core, peaks at the junctions, the pivots of the clamped arms, and settles to an intermediate baseline in the deeper flanks. **(B)** Mean roll standard deviation of flexible versus ordinary steps within each region: the two are equivalent at every position (core 6.3 vs 6.4°, junction 13.9 vs 14.1°, deep flank 10.6 vs 9.6°), showing that a step’s flexibility is determined by its position relative to the clamp, not by its sequence.

**Supplementary Figure S7.**
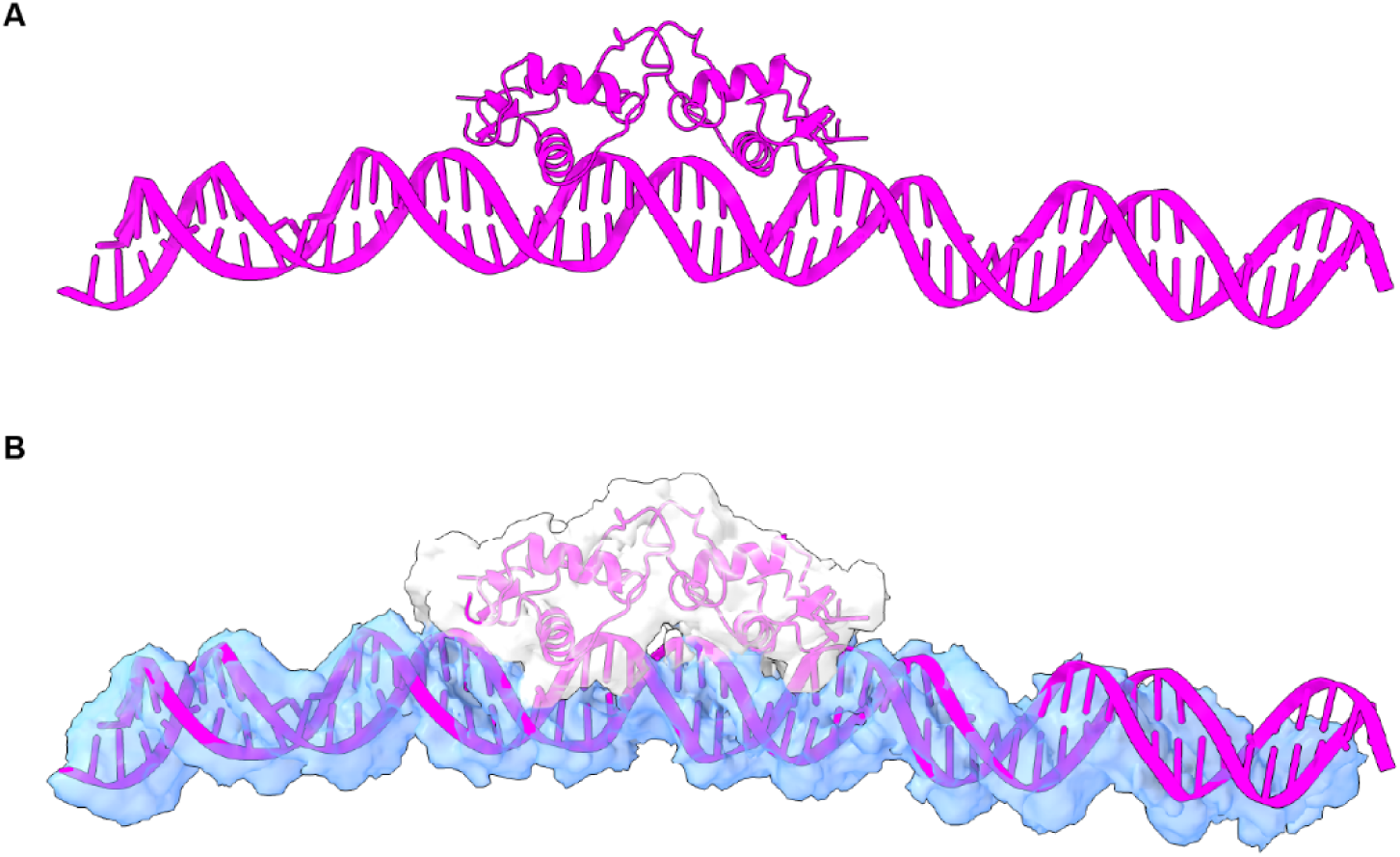
AlphaFold predicts a single conformation approximating the I-shape. As a single-structure prediction method, AlphaFold returns one model, which most closely matches the nearly linear I-shape; the curved C- and S-shapes, and the continuous landscape they sample, are not represented. (**A**) AlphaFold model of the ERα–57-bp DNA complex. (**B**) Superposition of the predicted model onto the I-shape map, showing close agreement at the interface and flanking arms.

**Supplementary Table S1.** Cryo-EM data collection of the ER–DNA complex and refinement statistics for the core ER–ERE interface.

| **Data collection** | **The ER in complex with 57-bp DNA** |
|---|---|
| Magnification | 81,000 |
| Voltage (kV) | 300 |
| Electron Microscope | Krios-GIF-K3 |
| Defocus (um) | -0.8 to -1.5 |
| Energy filter width (eV) | 20 |
| Pixel size (Å) | 1.07 (0.535<sup>a</sup>) |
| Total dose (e<sup>-</sup>/Å<sup>2</sup>) | 40.5 |
| Number of frames | 50 |
| Number of micrographs | 7,206 |
| Number of Initial particles | 8,693,406 |
| **Refinement** | **The core DBD-ERE interface** |
| Number of total particles<sup>b</sup> | 263,093 |
| Resolution (GS-FSC, 0.143; Å)<sup>c</sup> | 2.99 |
| Model composition |  |
| Chains | 4 |
| Residues | 138 |
| Nucleotide | 34 |
| Atoms | 1,756 |
| R.m.s. deviations |  |
| Bond lengths (Å) | 0.005 |
| Bond angles (°) | 0.771 |
| Reconstruction symmetry | C1 |
| **Validation** |  |
| MolProbity score | 2.36 |
| Clash score | 14.50 |
| Ramachandran plot |  |
| Outliers (%) | 0.00 |
| Allowed (%) | 8.21 |
| Favored (%) | 91.79 |
| Map-model correlation<sup>d</sup> | 0.70 |

<sup>a</sup>Super-resolution pixel size.
<sup>b</sup>The 263,093 particles used for core-interface refinement are fewer than the combined three-class total (271,988) because an additional round of 2D classification preceded merging (**Supplementary Fig. S2**).
<sup>c</sup>Gold-standard Fourier-shell correlation, 0.143 threshold.
<sup>d</sup>Model–map correlation is 0.70 over the core DBD–ERE interface, where the map is best resolved.

